# 4-Thiouridine substitution mitigates RNase H1 off-targeting and toxicity of gapmer antisense oligonucleotides

**DOI:** 10.64898/2026.12.15.774138

**Authors:** Daniël van Leeuwen, Yunyue Wang, Roja Gandhimathi, Milda Nainyte, Lajos Kalmar, Stephanie Ling, Marion MacFarlane, Anne E. Willis, Patrik Andersson, Ritwick Sawarkar

**Author notes:** Lead Contact: Ritwick Sawarkar. Equal contribution: Daniël van Leeuwen, Yunyue Wang. **Correspondence: Daniël van Leeuwen**, Clinical Pharmacology and Safety Sciences, Biopharmaceuticals R&D, AstraZeneca, 431 83 Mölndal, Sweden., *Email:*; **Patrik Andersson**, Clinical Pharmacology and Safety Sciences, Biopharmaceuticals R&D, AstraZeneca, 431 83 Mölndal, Sweden., *Email:*; **Ritwick Sawarkar**, MRC Toxicology Unit and Departments of Biochemistry, Genetics and Pharmacology, University of Cambridge, Cambridge, United Kingdom, *Email:.

## Abstract

RNase H1 dependent Anti-Sense Oligonucleotides (ASOs) represent a transformative class of sequence-specific therapeutics which function by recruiting RNase H1 to degrade cellular transcripts with sequence complementarity. This mechanism can lead to unintended degradation of near-cognate off-target (OffT) transcripts requiring specific assessment before ASO candidates are progressed into clinical studies. In addition, broad OffT effects are associated with in vitro and in vivo acute cytotoxicity. Hence, extensive pre-clinical work is required to empirically test ASO OffT before *in vivo* and clinical studies. Here, through a systematic screen, we identify 4-thiouridine (4sU) as a novel nucleobase modification that significantly reduces ASO OffT effects. We demonstrate that 4sU incorporation across diverse ASO sequences preserves robust on-target silencing while reducing cytotoxicity across multiple cell lines. Global transcriptomic profiling shows reduction in OffT downregulation in cells treated with 4sU-ASO compared to the unmodified ASO. Mechanistically, we show that 4sU exerts a modulation of RNase H enzymatic activity with OffT RNA compared to OnT RNA. Our work presents a critical discovery for the future design of next-generation, high-fidelity antisense oligonucleotide therapeutics with improved cytotoxicity and OffT profile.

## INTRODUCTION

Antisense oligonucleotides (ASOs) have emerged as a powerful therapeutic modality for the sequence-specific modulation of gene expression (1, 2). Among these, 14- to 20-nt-long chimeric ‘gapmer’ ASOs are made of a central DNA gap flanked by chemically modified ‘wings’ that reduce oligonucleotide degradation and increase affinity to RNA. The central DNA gap binds target cellular RNA with full sequence complementarity and recruits RNase H1 for the on-target (OnT) RNA cleavage (3–5). However, ASOs can also bind to cellular RNA with near-perfect sequence complementarity leading to inadvertent degradation of these off-targets (OffT), with the potential to trigger organ-level pathology (6–8). Certain ASO sequences can induce hepatotoxicity in mice which is dependent on RNase H1 as a result of unintended OffT RNA degradation (7, 9). Hence, a large amount of empirical testing to assess OffT and cytotoxicity is required in pre-clinical studies of candidate ASO (10).

To reduce the resources required for pre-clinical OffT and toxicity studies, current research has shifted toward a rational design framework for candidate ASO integrating thermodynamic optimization of ASO sequence with chemical modifications. A critical strategy involves tuning the “specificity window”—the gap between potency of cleaving the intended target and OffT liability (11). This balance is fundamentally governed by the thermodynamics of hybridization: a parabolic relationship exists between the melting temperature (Tm) of the ASO-RNA duplex and knockdown efficiency. While high-affinity modifications enhance potency, excessively stable heteroduplexes have higher hepatotoxic potential (10), requiring extensive pre-clinical toxicity assessment. Beyond thermal stability, the physical architecture of the ASO provides a lever for specificity. Extending the length of a gapmer (e.g., from 14-mers to 18-mers) can widen the specificity window (12). This is achieved by disproportionately weakening the binding affinity of mismatched OffT relative to the perfectly matched OnT sequence (12, 13). Furthermore, the spatial arrangement within the heteroduplex is a major determinant of nuclease activity. Structural studies indicate that the placement of specific mismatch motifs (such as an A-dA mismatch at the 3’ end of the DNA gap) promote cleavage for both OffT and OnT RNA, suggesting that mismatch arrangements can also play an important role in OffT cleavage and toxicity (14).

Strategic chemical modifications of the internal DNA gap have been shown to reduce OffT activity. While a DNA gap is required for RNase H1 recruitment, the introduction of 2’-O-methyl or 2’-O-methoxyethyl in the sugar within the DNA gap can diminish toxicity by lowering the overall cleavage potential at OffT sites, though this often occurs at the expense of OnT activity (3, 15). Chemical modification of the nucleobases within the DNA gap would provide a promising frontier for improving target RNA selectivity. For example, single 2-thio- and C5-triazolylphenyl-deoxythymidine modifications have been shown to enhance ASO selectivity, even though their efficacy is highly position-dependent and these modifications can also inadvertently boost OffT cleavage in certain configurations (16). Similarly, while 2-N-(2-pyridyl) guanine modifications have been shown to suppress hybridization-dependent OffT effects, they often necessitate a sacrifice in OnT cleavage rates, and their selectivity remains highly sequence-dependent (17). Despite these advancements, there remains an urgent need in ASO design to uncouple potency from OffT to reduce the current extensive pre-clinical ASO candidate-optimization and toxicity assessment. Here, we address the cellular basis of ASO toxicity in cultured cell lines and discover that a new nucleobase modification not only reduces toxicity but also mitigates OffT effects, without affecting potency.

## Material and Methods

### Oligonucleotides

Standard ASO gapmers were synthesised on an ÄKTA Oligopilot 10 system by using commercially available DNA phosphoramidate buildings blocks and PS 5G UnyLinker support (GE Healthcare). 4sT, and 4sU modified ASO gapmers were synthesised a K&A synthesizer (Sierra BioSystems) using commercially available DNA phosphoramidate buildings blocks and CPG solid support (Glen Research). All ASOs were stored and provided as 1 mM stocks in water by the AstraZeneca Compound Management. Additional ASO gapmers with base modifications were ordered as powder from WuXi and reconstituted 1 mM in water before use. All off-targets were predicted against the full human transcriptome as described previously (28) and reported in Supplementary Table S1.

### Cell culture and ASO transfections

A549 Cas9 cells (ATCC, Cat# CCL-185; carrying the ODInCas9 cassette, (29)), HepG2 (ATCC, Cat# HB-8065), and PC9 Cas9 cells (ECACC, Cat# 90071810; transduced with lentiviral pKLV2-EF1a-Cas9Bsd-W) were cultured in Ham’s F-12K, Eagle’s Minimum Essential Medium (EMEM), and Roswell Park Memorial Institute (RPMI) 1640 media (Gibco), respectively. All growth media were supplemented with 10% FBS (Gibco), and cells were maintained under standard incubator conditions (37 °C, 5% CO₂). The Vi-CELL XR Cell Viability Analyzer (Beckman Coulter) was used for cell counting. All cells tested negative for mycoplasma contamination and were also authenticated by the AstraZeneca CellBank through STR profiling. ASO transfection mixtures were prepared in opti-MEM (Gibco).

### RNase H1 knockdown

300.000 cells were seeded into 6-well plates. After 24 hours, 1 mL medium was removed from each well, and the first siRNA transfection was performed by preparing a lipofectamine solution containing 30 μL Lipofectamine RNAiMAX in 600 μL Opti-MEM. For each siRNA, 10 μL of 10 μM siRNA stock was diluted with 300 μL of the lipofectamine solution to achieve a final concentration of 25 nM siRNA. Control (4390843) and RNaseH1 (s48357) siRNAs from Thermo Scientific were used. Cells were incubated for an additional 24 hours, after which a second identical transfection was performed using the same protocol. Following the second transfection, cells were harvested and seeded in 24-well plates for RNase H1 functional knockdown assessment and in 384-well plates for apoptosis measurements.

### OnT silencing

For OnT silencing measurements, cells were trypsinized, pelleted and snap frozen after 48 hours of ASO transfection. For RNA-seq, cells were trypsinized, pelleted and snap frozen after 24 hours of 50 nM ASO transfection. Total RNA was purified using the RNeasy micro kit (Qiagen) on a QIAcube instrument (Qiagen). Concentrations were subsequently measured on a NanoDrop 8000 Spectrophotometer instrument (Thermo Scientific). cDNA was synthesized from 500 ng input total RNA using the High-Capacity cDNA Reverse Transcription kit (Thermo Scientific) on a VeritiPro thermal cycler (Thermo Scientific). cDNA was diluted 5x in RNase-free water before proceeding with quantitative PCR (qPCR): 3 µl of diluted cDNA was combined with 7 µl Taqman Fast Advanced Master Mix (Thermo Scientific) in each well, the qPCR plate spun down and run a QuantStudio 7 Flex instrument (Thermo Scientific) using standard settings. The following Taqman Gene Expression assays (FAM) were used: GAPDH (Hs99999905_m1), MALAT1 (Hs00273907_s1), and PCSK9 (Hs00545399_m1). qPCR data were analysed using the 2(-Delta Delta C(T)) method2 (30).

### High-throughput cell seeding and ASO transfection

Cells were seeded into 384-well microplates (Greiner Bio-One, 781091) at a density of 2,000 cells per well in 10 µL of culture medium using a Multidrop Combi Reagent Dispenser equipped with a small-tube plastic dispensing cassette (Thermo Fisher Scientific) and incubated overnight to adhere. ASO source plates (Greiner Bio-One, Cat# 784201) containing a 10-point, half-log (1:3.162) dose–response series (top concentration 1.25 µM) were generated on an Echo Acoustic Liquid Handler (Beckman Coulter) as previously described (28). Transfection complexes were prepared by adding 10 µL of Lipofectamine 2000 master mix per well via Multidrop Combi and incubating for 30 min at room temperature. Complexes were transferred to cell plates using a Bravo Automated Liquid Handling Platform fitted with a 384-well head (Agilent Technologies). Staurosporine (Merck) served as a control, transferred acoustically to cell plates in lipid-free medium at concentrations indicated in the figures.

### Apoptosis measurement

Apoptosis was measured 48 h post-transfection as described previously (28) using the Caspase-Glo 3/7 Assay (Promega). Reconstituted Caspase-Glo 3/7 reagent (10 µL/well) was added, and plates were incubated on an orbital shaker (30 min at 700 rpm) at room temperature before reading luminescence on an EnVision Microplate Reader (PerkinElmer). All viability and apoptosis values were normalized to mock-transfected control wells.

### Cell Viability Measurement

Cell viability was evaluated 72 h post-treatment (28) using the CellTiter-Fluor Cell Viability Assay (Promega). Reagents were thawed at room temperature, and 5 µL of GF-AFC substrate was added per 5 mL of assay buffer. Reconstituted reagent (5 µL/well) was dispensed via Multidrop Combi. Plates were agitated on an orbital shaker (30 s at 700 rpm), incubated at 37 °C for 30 min, and fluorescence was recorded on a PHERAstar FSX Microplate Reader (BMG Labtech) using 410 nm excitation and 480 nm emission filters. Data analysis of the apoptosis and cell viability assays were performed in PRISM version 10 (GraphPad).

### Live-cell proliferation measurement

For real-time proliferation monitoring and imaging, cells were seeded in 384-well plates (PhenoPlate Cell Carrier Ultra, PerkinElmer) at a density of 500 cells per well in 10 µL of complete medium using a Multidrop Combi Reagent Dispenser equipped with a large tube plastic tip dispensing cassette (Thermo Scientific). Immediately after seeding, cells were transfected with 25 nM guide RNAs (Horizon Discovery, Dharmacon) using Lipofectamine RNAiMAX (0.25% v/v; Thermo Fisher Scientific). Following a 72 h incubation period, ASOs were prepared on the Echo Acoustic Liquid Handler (Beckman Coulter) as described previously (28), mixed with fresh medium, and added to cells gymnotically (free uptake without transfection reagent). Cell confluence was subsequently monitored in real time using the Incucyte Live-Cell Analysis System (Sartorius), with phase-contrast images acquired at regular intervals over the entire duration of the experiment.

Cells were seeded in 384-well plates (PhenoPlate Cell Carrier Ultra, PerkinElmer) at a density of 2,000 cells per well in 10 µL of complete medium using a Multidrop Combi Reagent Dispenser equipped with a large tube plastic tip dispensing cassette (Thermo Fisher Scientific). After 24 h, ASOs were prepared on the Echo Acoustic Liquid Handler (Beckman Coulter) as described previously (28) and complexed with Lipofectamine 2000 (0.25% v/v; Thermo Fisher Scientific) prior to addition to cells. Cell confluence was subsequently monitored in real time using the Incucyte Live-Cell Analysis System (Sartorius), with phase-contrast images acquired at regular intervals over the entire duration of the experiment. Confluence quantification was performed using the integrated Incucyte analysis software (Sartorius).

### Immunofluorescence analysis

Cells seeded in 384-well microplates were transfected with ASOs using Lipofectamine 2000 (0.25% v/v; Thermo Fisher Scientific). At 48 h post-transfection, cells were fixed with 4% PFA for 20 min at room temperature, followed by permeabilization and blocking with modified blocking buffer (MBB) for 1 h. Plates were incubated with primary antibodies against PS-ASO (AstraZeneca in-house antibody, 1:1,000), LAMP1 (Thermo Fisher Scientific, 14-1079-37, 1:100), TOM20 (mitochondria), and GM130 (Golgi apparatus), followed by appropriate fluorophore-conjugated secondary antibodies and Hoechst 33342 nuclear counterstain (Thermo Fisher Scientific, 1:4,000). Confocal images were acquired on a Yokogawa CV8000 high-content spinning-disk system and analyzed using Signal Imaging Artist software (Yokogawa) to quantify nuclear-to-cytoplasmic ASO intensity ratios and organellar colocalization. Data visualization and statistical testing were performed in Python.

### RNA-seq and data analysis

Following 24 h of transfection with 50 nM ASO, cells were trypsinized, pelleted, and snap-frozen. Total RNA was purified using the RNeasy Micro Kit (Qiagen) on an automated QIAcube instrument (Qiagen), and RNA concentrations were subsequently measured using a NanoDrop 8000 Spectrophotometer (Thermo Scientific). Sequencing libraries were prepared using the TruSeq Stranded mRNA kit according to the manufacturer’s protocol.

Samples were sequenced on an Illumina NextSeq 2500 platform in paired-end mode with a read length of 75 bps. The paired-end raw sequencing data were quantified using Salmon (v1.10.3; https://www.nature.com/articles/nmeth.4197) indexed against the human gentrome (combined genome and transcriptome) from the GRCh38 assembly. Transcript-level quantification estimates were imported into R using the tximport package (v1.36.1) and analyzed for differential expression using a standard DESeq2 pipeline (v1.48.1; https://link.springer.com/article/10.1186/s13059-014-0550-8).

To screen for potential off-target binding, BLASTn (v2.17.0) was utilized to search the complete human transcriptome for coding region sequences exhibiting fully matching, 1-mismatch, or 2-mismatch alignments relative to the ASO target sequence. All differential expression and mismatch datasets were processed and visualized in R (v4.5.0) using the tidyverse, ggfortify, EnhancedVolcano, ggrepel, patchwork, and ggpubr packages.

### Establishment of Stable PC9 Cell Lines Expressing RNase H1 Variants

Stable PC9 cell lines expressing V5-tagged human RNase H1 variants were generated using PC9_Cas9 parental cells (kindly provided by AstraZeneca). Cells were seeded and transfected with 2.5 µg of either ppyCAG_RNaseH1_WT (catalytically active) or ppyCAG_RNaseH1_D210N (catalytically inactive) plasmids using Lipofectamine 3000 (ThermoFisher Scientific) according to manufacturer’s instructions. The transfection-medium was replaced with fresh medium after 6 h.

At 48 h post-transfection, stable transformants were selected using 100 µg/mL hygromycin B, with medium replenishment every 2 days until resistant clones emerged. Successful expression was validated via western blot analysis of whole-cell lysates using an anti-V5 antibody (Cell Signaling Technology, #13202). The presence of a ∼35 kDa band confirmed the expression of the V5-tagged wild-type or D210N mutant proteins.

### Template Preparation and *In Vitro* Transcription (IVT)

For single-target experiments, DNA templates corresponding to OnT and a single-mismatch OffT sequence were synthesized (Sigma-Aldrich) with identical flanking sequences surrounding the ASO-targeting site:

- OnT: 5’

TAATACGACTCACTATAGGGACACTCTTTCCCTACACGACGCTCTTCCGA

TCTCAAGCACCTCTTGGCTGATGGGTTTT**G**TAGCAGGCGATGCCACCTAAGATCGGAAGAGCACACGTCT 3’

- OffT: 5’

TAATACGACTCACTATAGGGACACTCTTTCCCTACACGACGCTCTTCCGATCTCAAGCACCTCTTGGCTGATGGGTTTT**A**TAGCAGGCGATGCCACCTAAGATCGGAAGAGCACACGTCT 3’

For high-throughput specificity profiling, an oligonucleotide library containing 4096 distinct ASO-26 target candidates with 0–6 mismatches (1 OnT + 4095 OffT) was synthesized as a pooled oligonucleotide pool (Twist Bioscience). To simulate transcriptomic complexity and reflect variable sequence contexts across different genes sharing identical target sites, an upstream 16-nuclotide randomized region (16N) was incorporated flanking the target site. The 16N sequence space was computationally filtered prior to synthesis to ensure that: (1) no sequence was complementary to any of the 4096 target variants, and (2) sufficient sequence divergence was maintained to prevent off-target hybridization or spurious ASO-26 binding and cleavage.:

- Oligo library:

5’ TAATACGACTCACTATAGGGACACTCTTTCCCTACACGACGCTCTTCCGATCTCANNNNNNNNNNNNNNNNTGGGTTNNNNNNCAGGCGATGCCACCTAAGATCGGAAGAGCACACGTCT 3’

Templates were amplified via PCR using Q5 High-Fidelity 2X Master Mix (New England Biolabs, #M0492L) with forward (5’-TAATACGACTCACTATAGGGACA-3’) and reverse (5’-GTGTGTCCTGTGTCGA-3’) primers. Cycling was performed on a ProFlex thermal cycler with an initial denaturation at 98°C for 5 min, followed by 40 cycles of 98°C (10 s), 59°C (20 s), and 72°C (1 min). PCR products were resolved on a 1.5% agarose gel, purified using the QIAquick PCR Purification Kit (Qiagen), and quantified.

*In vitro* transcription was conducted using the HiScribe T7 High Yield RNA Synthesis Kit (NEB, #E2040S) for 16 h at 37°C. Template DNA was removed using TURBO DNase (Thermo Fisher, #AM2238) at 0.1 U/µL. The resulting 100-nt RNA transcripts were purified by 15% denaturing urea-PAGE, visualized with SYBR Gold, and excised. RNA was crushed using Squisher™-Single (Zymo Research) and eluted in buffer (20 mM Tris-HCl pH 7.5, 0.25 M NaOAc, 1 mM EDTA) overnight at 4°C, followed by TRIzol-chloroform extraction and spectrophotometric quantification (NanoDrop).

### Immunoprecipitation of V5-Tagged RNase H

RNase H1 proteins were isolated using V5-Trap® Magnetic Agarose (ChromoTek). To minimize non-specific RNA binding, beads intended for the D210N variant were pre-blocked with 2 mg/mL BSA for 1 h at 4°C. Cells were lysed in ice-cold lysis buffer (50 mM Tris-HCl pH 7.5, 250 mM NaCl, 0.1% NP-40, 2 mM EDTA, 10% glycerol) containing protease inhibitors (Roche). Lysates were clarified at 10,000 × g for 10 min at 4°C.

Cleared lysates were incubated with V5-Trap beads for 1 h at room temperature. Following three washes in ice-cold wash buffer (50 mM Tris-HCl pH 7.5, 150 mM NaCl, 0.05% NP-40), the active WT RNase H1 was eluted in 15 µL of elution buffer (10 mM HEPES-KOH pH 9.0, 200 mM MgCl₂, 0.25 mM EDTA, 250 mM KCl, 0.3% NP-40, 20% glycerol, 2 mg/mL V5 peptide) at 25°C for 1 h. The inactive D210N variant was maintained on-bead for subsequent binding assays.

### RNase H1 Cleavage and Binding Assays

For cleavage assays, RNA targets were hybridized to ASOs (parental or 4sU-modified) at a 2:1 molar ratio in annealing buffer (50 mM Tris-HCl, 250 mM NaCl). Duplexes were formed by heating to 95°C for 5 min, followed by slow cooling to room temperature. Cleavage was initiated by adding 15 µL of eluted active RNase H1 to the duplexes in reaction buffer (50 mM Tris-HCl, 75 mM KCl, 3 mM MgCl₂, 10 mM DTT, 0.1 mg/mL BSA) and incubated at 37°C for 10 min. Products were analyzed on 15% denaturing urea-PAGE.

For binding assays, RNA–ASO duplexes (formed with 20-fold ASO excess) were serially diluted and incubated with BSA-blocked V5-Trap beads (carrying D210N RNase H1) for 1 h at room temperature in binding buffer (20 mM HEPES pH 7.0, 50 mM NaCl, 1 mM EDTA, 1 mM DTT, 5% glycerol, 0.1% NP-40, 1 mg/mL BSA). After a single wash, bound RNA was recovered via TRIzol-chloroform extraction and ethanol precipitation. Relative RNA levels were determined by RT-qPCR (PrimeScript™ RT Reagent Kit, Takara, RR047A) using specific primers (RT/Reverse: 5’-AGACGTGTGCTCTTCCGATCT-3’; Forward: 5’-ACACTCTTTCCCTACACGACG-3’).

#### Normalization and Scaling

Biological replicates were aligned via inter-replicate scaling factors derived from replicate R1 to account for technical variance between experimental runs. Binding kinetics were subsequently intra-normalized to the 1-fold RNase H concentration within each treatment group.

### High-Resolution Melting (HRM) Analysis

The thermodynamic stability of 14-mer RNA-ASO duplexes was determined using High-Resolution Melting. RNA targets (5 µM) and ASOs (10 µM) were mixed in buffer (50 mM Tris-HCl, 250 mM NaCl) containing 1X EvaGreen dye (Cambridge Bioscience). Analysis was performed on a QuantStudio 6 qPCR system. Samples were annealed at a cooling rate of 0.1°C/s from 95°C to 10°C. Fluorescence data were then acquired during a temperature ramp from 10°C to 95°C in 0.1°C increments with a 2 s hold time. All experiments were performed in triplicate and repeated across two independent plates.

### Data visualizations

Data visualizations and statistical plots were generated using RStudio. Schematic diagrams and graphical abstract were created with BioRender.com.

## Results

### Functional RNase H1 knockdown rescues ASO cytotoxicity

Depending on the sequence, ASOs have been reported to show a wide range of cytotoxicity in cell lines and/or hepatotoxicity in mice (Supplementary Table S1). By quantifying Caspase3/7 activity as a measure of cytotoxicity via apoptosis, we recapitulated previously published ASO cytotoxicity in PC9 cells (Fig. 1A). We then tested if the observed ASO cytotoxicity is dependent on RNase H1. The data show that siRNA depletion of RNase H1 expectedly impaired ASO-mediated silencing of OnT RNA (Fig. S1A, B). RNase H1 knockdown significantly attenuated cytotoxicity via apoptosis caused by several ASOs, and importantly fully restored cell viability comparable to mock treatment (Fig. 1B, C). CRISPR/Cas9-mediated depletion using single-guide against RNase H1 (sgRNASEH1) replicated the results obtained with siRNA (Fig. 1D, E; S1C, D). Direct real-time observation of cellular proliferation further confirmed that RNase H1 depletion not only reduced apoptosis but also fully restored proliferation capacity (Fig. S2). Furthermore, RNase H1 depletion had no effect on apoptosis and cytotoxicity induced by staurosporine (Fig. S1E), a potent pan-kinase inhibitor known to activate apoptotic signaling (18). Collectively, these observations suggest that the RNase H1 depletion does not disrupt global apoptotic signaling, but rather specifically impairs ASO-mediated cytotoxicity.

**Figure 1.**
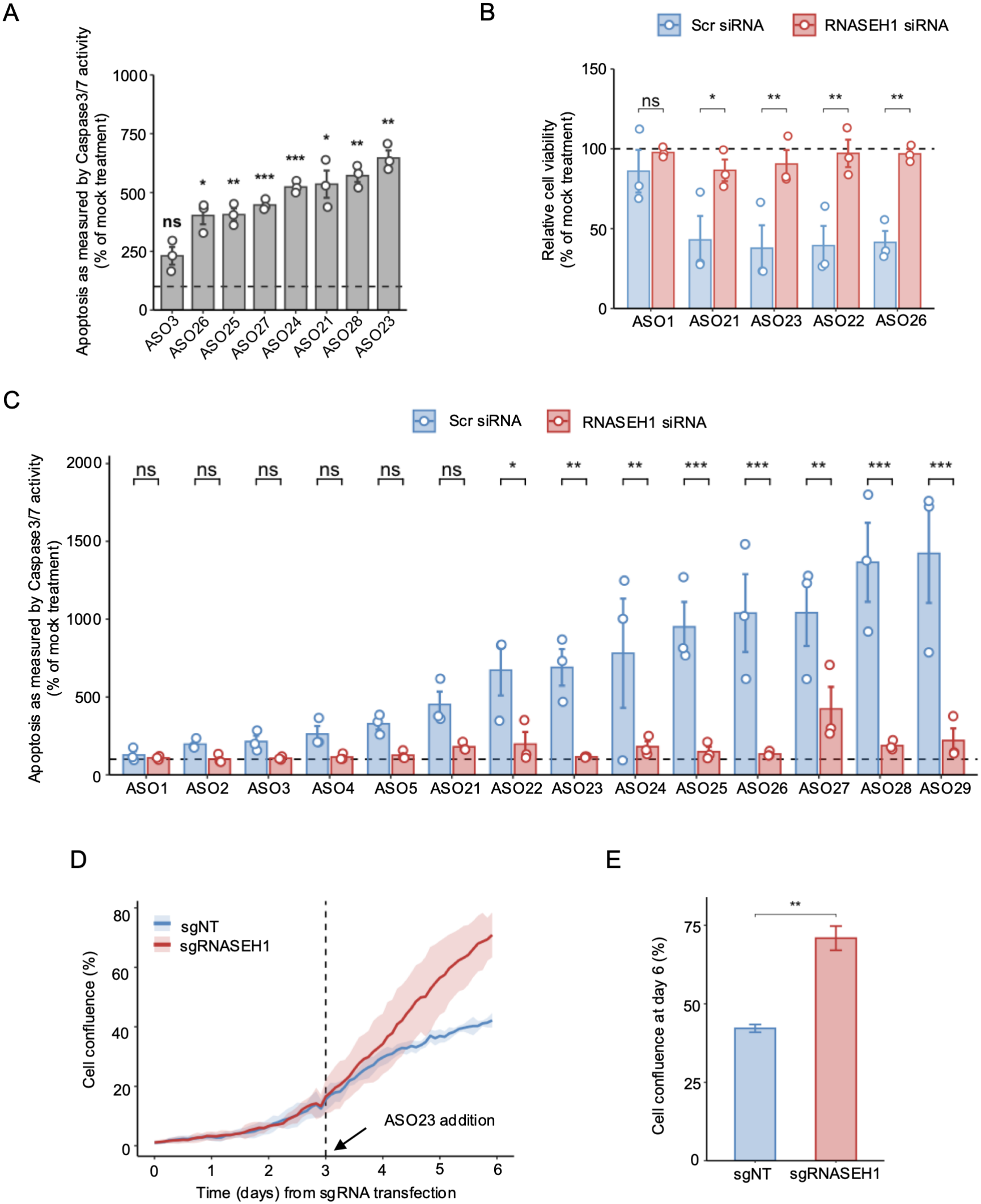
Quantitative assessment of ASO-induced changes in growth of PC9 cells with or without functional RNase H1. **(A)** Barplots showing apoptosis as measured by Caspase3/7 activity assay in PC9 cells 48 hours post-transfection with indicated ASOs (39 nM). **(B)** Barplots showing cell viability in PC9 cells 72 hours post-transfection with indicated ASOs (39 nM). PC9 cells were treated with siRNA targeting RNase H1 (RNASEH1 siRNA) or scrambled control (Scr siRNA). **(C)** Barplot showing apoptosis as measured by Caspase3/7 activity assay in PC9 cells 48 hours post-transfection with indicated ASOs (39 nM under Scr siRNA or RNASEH1 siRNA knockdown conditions. Data in **(A-C)** represent mean ± SEM (n = 3 biological replicates); ns, not significant; *\*P < 0.05; **P < 0.01 and ***P < 0.001* by Šídák’s multiple comparisons test. **(D, E)** Real-time and endpoint monitoring of PC9 cell proliferation under gymnotic ASO23 uptake. Cells were transfected with non-targeting control (sgNT) or RNase H1-targeting sgRNA (sgRNaseH1) before ASO addition. **(D)** Real-time phase object confluence monitoring; the vertical dashed grey line denotes the addition of ASO23 (20 µM) on day 3. Solid lines represent the mean and shaded areas indicate SEM (n = 3 biological replicates). **(E)** Endpoint quantification of cell confluence at approximately 6 days post-seeding. Bars represent mean ± SEM (n = 3 biological replicates). ns, not significant; *\*\*P < 0.01* by Welch’s *t*-test.

### Nucleobase modification 4sU mitigates ASO-induced cytotoxicity while retaining OnT potency

The dependence of ASO cytotoxicity on RNase H1 suggested a potential mediator of cytotoxicity to be the RNA: ASO heteroduplex which recruits RNase H1. The hybridization of ASO with RNA critically depends on the nucleobases (19–23) Since the ASO nucleobases can be chemically modified to alter the stability and/ or structure of RNA: ASO heteroduplex, different nucleobase modifications were tested to identify those which could mitigate cytotoxicity. We systematically screened a panel of 8 distinct substitutions of Thymine within the DNA gap region of the highly cytotoxic ASO26 (Fig. 2A; Supplementary Table S2). We quantified the effect of the nucleobase modifications on cytotoxicity via apoptosis and potency in reducing the OnT PCSK9 mRNA. Surprisingly, three out of 8 modifications - rU, 4sdT and 4sU - significantly reduced cytotoxicity of the parental ASO26 with Thymine (T; Fig. 2B). Four out of 8 modifications - 2sU, 4sdU, 4sdT and 4sU - retained potency and reduced the mRNA levels of the target PCSK9 comparable to the parental ASO26 (Fig. 2C). Thus, 4sT and 4sU modifications not only significantly reduced toxicity but also retained OnT potency. We focussed our studies on 4sU as this modification was more effective in reducing the cytotoxicity than 4sdT (Fig. 2B).

**Figure 2.**
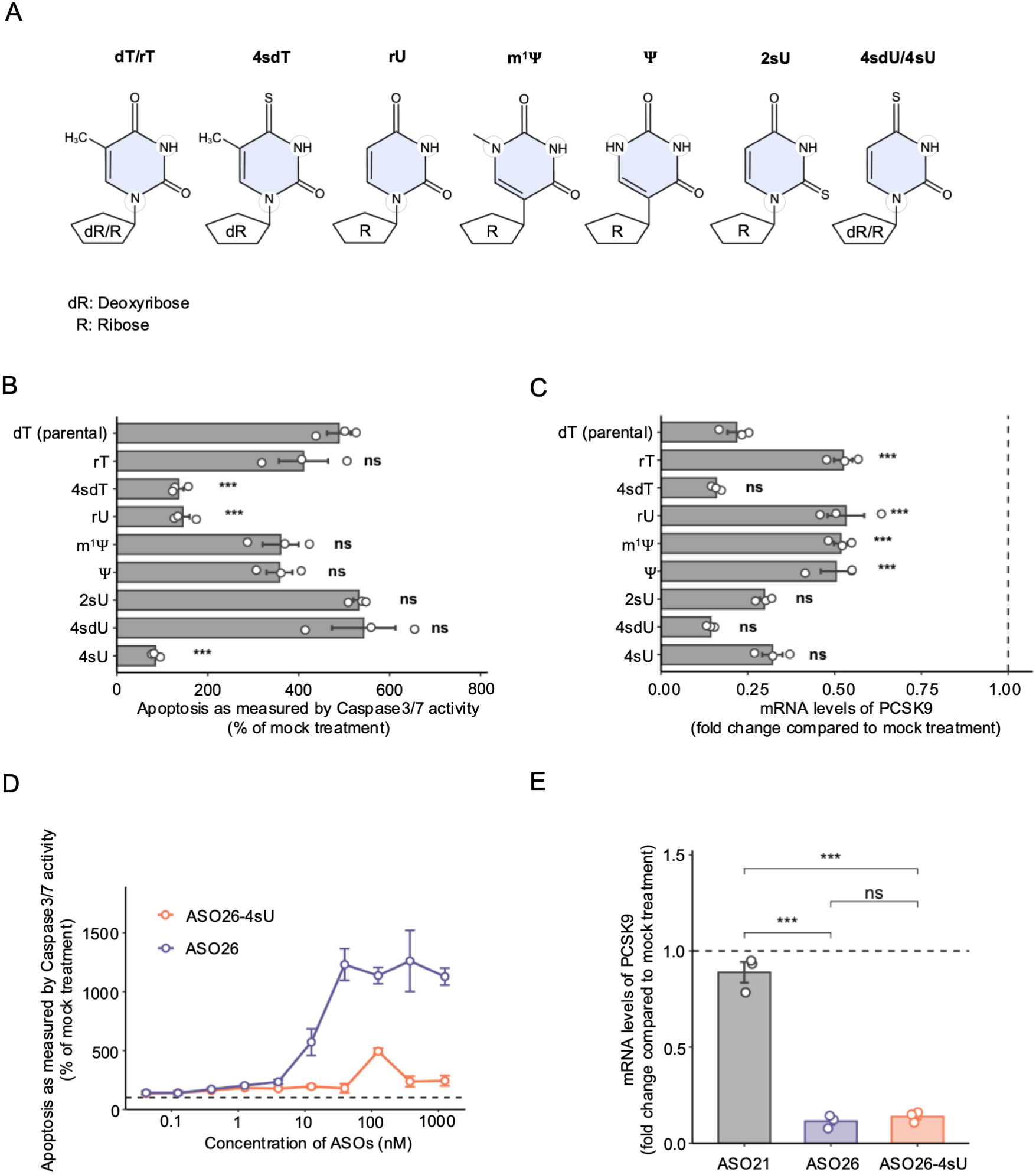
Modified nucleobases reduce toxicity while maintaining OnT silencing. **(A)** Chemical structures of modified nucleoside analogs comprising modified nucleobases conjugated to either deoxyribose (dR) or ribose (R) sugar moieties. Abbreviations: dT, 2′-deoxythymidine; rT, ribothymidine; 4sdT, 4-Thio-2’-deoxyuridine; rU, ribouridine; m1Ψ, N1-Methylribopseudouridine; Ψ, pseudouridine; 2sU, 2-hiouridine; 4sdU, 4-Thio-2′-deoxyuridine; 4sU, 4-Thiouridine. **(B, C)** Screening of a modified nucleoside analogs described in **(A)** within ASO26. PC9 cells were evaluated 48 h post-transfection with the indicated modified ASOs (39 nM) for **(B)** apoptosis induction via Caspase3/7 activity assay and **(C)** PCSK9 mRNA knockdown efficiency via qPCR. Data represent mean ± SEM (n = 3 biological replicates). *\*\*\*P < 0.01*; ns, not significant by Dunnett’s multiple comparisons test compared to the control ASO (T (parental)). **(D, E)** Evaluation of apoptosis induction **(D)** and corresponding PCSK9 mRNA (OnT of ASO26) silencing potency **(E)** by ASO26 and ASO26-4sU in PC9 cells. ASO21 was used as a non-targeting control. Data are represented as mean ± SEM (n = 3) independent experiments. *\*\*\*P < 0.001,* ns, not significant by two-tailed Student’s t-test.

4sU substitution at the position of Thymine in ASO26 reduced cytotoxicity at a range of ASO concentrations and retained OnT potency in three distinct cell lines - PC9 (Fig. 2D and E), A549 (Fig. S3A and B) and HepG2 (Fig. S3C and D). To determine if the protective effect of 4sU was sequence-dependent, we introduced the modification into two additional cytotoxic ASO sequences - ASO21 and ASO23 - neither of which had any direct cellular target with perfect complementarity (Supplementary Table S1). 4sU substitution significantly reduced toxicity of these two ASO sequences (Fig. S4 and S5). Importantly, the reduction of cytotoxicity accompanied full recovery of cellular proliferation, as shown by direct real-time observations (Fig. S4A-F and S5). Curiously, 4sU substitution at different positions within the DNA gap had differential impact on cytotoxicity (Fig. S4C, F and I), suggesting a position-dependent effect of 4sU substitution that requires future studies.

Finally, we investigated whether the reduced cytotoxicity was a result of altered cellular localization of 4sU-modified ASO. Quantitative analysis of subcellular distribution showed similar behaviour of 4sU-modified ASOs and their parental counterparts for three distinct ASO (Fig. S6). The proportion of ASO in the cytosol and the nucleus (Fig. S6A-C), or within different membrane-bound compartments in the cytosol - mitochondria, lysosome and Golgi (Fig. S6D-I) - was not altered due to 4sU modification in three distinct ASO. Taken together, our results provide strong evidence that 4sU modification reduces ASO cytotoxicity without affecting OnT potency or ASO subcellular distribution.

### Transcriptomic profiling reveals that 4sU selectively mitigates ASO OffT without compromising OnT silencing

To evaluate the global impact of 4sU-modified ASO on the cellular transcriptome, we performed RNA-seq analysis on PC9 cells treated with either the parental or 4sU-modified ASO26. Low ASO concentration of 50 nM used in the experiment ensured minimal secondary changes caused by cytotoxicity, focussing on early, and likely primary/ direct, effects of ASO on the transcriptome. Principal Component (PC) analysis showed global transcriptional similarity amongst biological triplicates of each of the samples, but the samples were distinct from each other (Fig. 3A). Transcriptomes of mock-treated and ASO26-treated groups significantly separated along the primary PC1, which accounted for 75.04% of the total variance (Fig. 3A). In comparison, mock-treated transcriptome is more similar to ASO26-4sU as they are mainly separated on secondary PC, accounting for only 8.79% variance. This transcriptome-wide separation of samples suggests that the introduction of 4sU in ASO26 significantly reduces the perturbations in the cellular transcriptome caused by the parental ASO26. The OnT effect on PCSK9 knock-down remained virtually identical between the two ASOs (Fig. 3B). Differential gene expression analysis confirmed that while the parental ASO26 induced widespread transcriptome-wide changes, 4sU modification significantly reduced the number of affected transcripts and the significance of changes (Fig. 3C, D). To investigate if 4sU modification reduces OffT effects, we quantified the downregulation of predicted OffT transcripts containing one or two mismatches with the ASO-sequence. The parental ASO caused significant OffT downregulation, especially in predicted OffT with one mismatch (Fig. 3E). The OffT downregulation effect of 4sU-modified ASO was significantly less compared to the parental ASO (Fig. 3E). These data suggest that 4sU modification effectively increases the “sequence-fidelity” of the ASO, minimizing hybridization-dependent OffT cleavage across the transcriptome while maintaining potent OnT activity.

**Figure 3.**
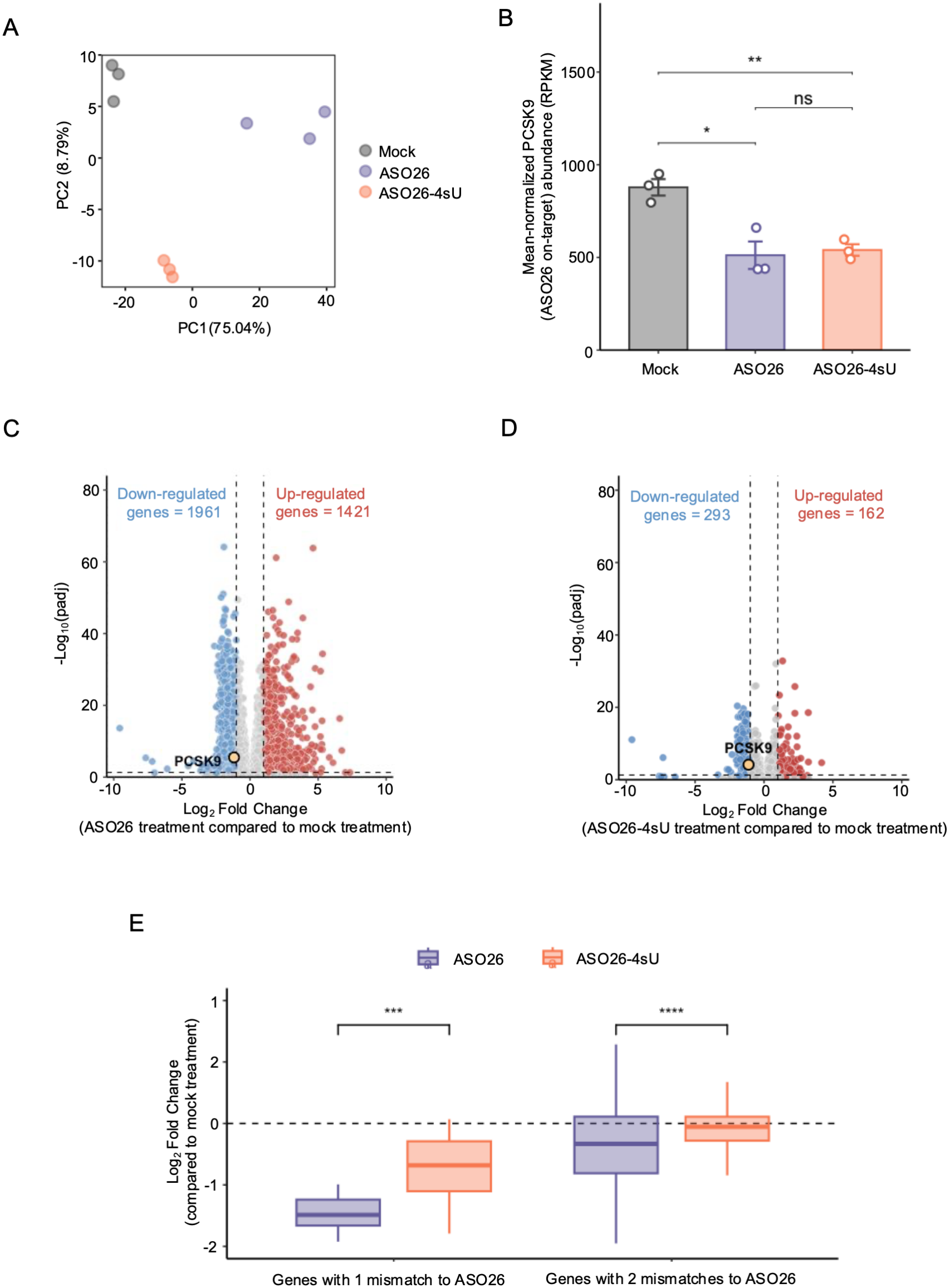
RNA-seq analysis reveals preservation of OnT potency and minimization of global OffT effects by 4sU-modified ASOs. **(A)** Principal component (PC) analysis demonstrating transcriptional clustering and variance among untreated (Mock), ASO26-treated, and ASO26-4sU-treated cells (n = 3 biological replicates per group). **(B)** Mean-normalized PCSK9 (OnT) transcript abundance (RPKM) across the indicated treatment conditions in (A*). *P < 0.05, **P < 0.01*; ns, not significant by two-tailed Student’s t-test. **(C, D)** Volcano plots displaying global differential gene expression changes induced by **(C)** ASO26 or **(D)** ASO26-4sU relative to the Mock control. Colored points indicate significantly perturbed genes meeting the threshold of adjusted P < 0.05 and absolute log₂ fold-change > 1 (upregulated in red, downregulated in blue, not-significant in gray). **(E)** Comparison of log₂ fold-change distributions between ASO26 and ASO26-4sU for predicted OffT transcripts containing 1 or 2 nucleotide mismatches. *\*\*\*P < 0.001, ****P < 0.0001* by two-tailed Student’s t-test.

### 4sU modification enhances ASO selectivity by attenuating hybridization and disrupting RNase H recruitment at OffT sites

What is the molecular mechanism underlying a reduction in OffT cleavage yet maintaining OnT activity seen in cell-based transcriptomes? The difference between OnT and OffT is typically one or two bases: while OnT is perfectly complementary to the ASO sequence, OffT has one or two mismatches with the ASO sequence. Since 4sU is a base modification that may alter base-pairing or structure of ASO-RNA heteroduplex, there are at least three possible mechanisms to explain 4sU-ASO selectivity which are not mutually exclusive. First, 4sU-modified ASO may form less stable heteroduplex with OffT compared to OnT RNA. Second, 4sU modification reduces RNase H binding to OffT ASO-RNA heteroduplex. Third, 4sU modification reduces cleavage activity RNase H against OffT, without affecting the activity against OnT RNA. We investigated these three possibilities.

To test if 4sU modification impacts heteroduplex stability, we employed High-Resolution Melting (HRM) analysis which uses the melting temperature (Tm) of DNA-RNA heteroduplex as an indicator of its stability (Fig. S7A). HRM distinguished between the Tm of DNA-RNA heteroduplexes with no mismatch from the Tm of those with single or two mismatches (Fig. S7B; Supplementary Table S3). We then determined the Tm of ASO-RNA heteroduplexes using ASO with or without 4sU modification and perfectly complementary OnT RNA or OffT RNA with one mismatched base-pair (Supplementary Table S3). As expected, ASO-OnT heteroduplex had significantly higher Tm compared to ASO-OffT sequence (Fig. 4A), similar to our observations with DNA-RNA heteroduplexes with and without one mismatch (Fig. S6B). ASO with 4sU modification significantly reduced Tm for both OnT and OffT heteroduplexes (Fig. 4A). Thus, 4sU modification destabilizes ASO: RNA heteroduplexes without or with a single mismatch.

**Figure 4.**
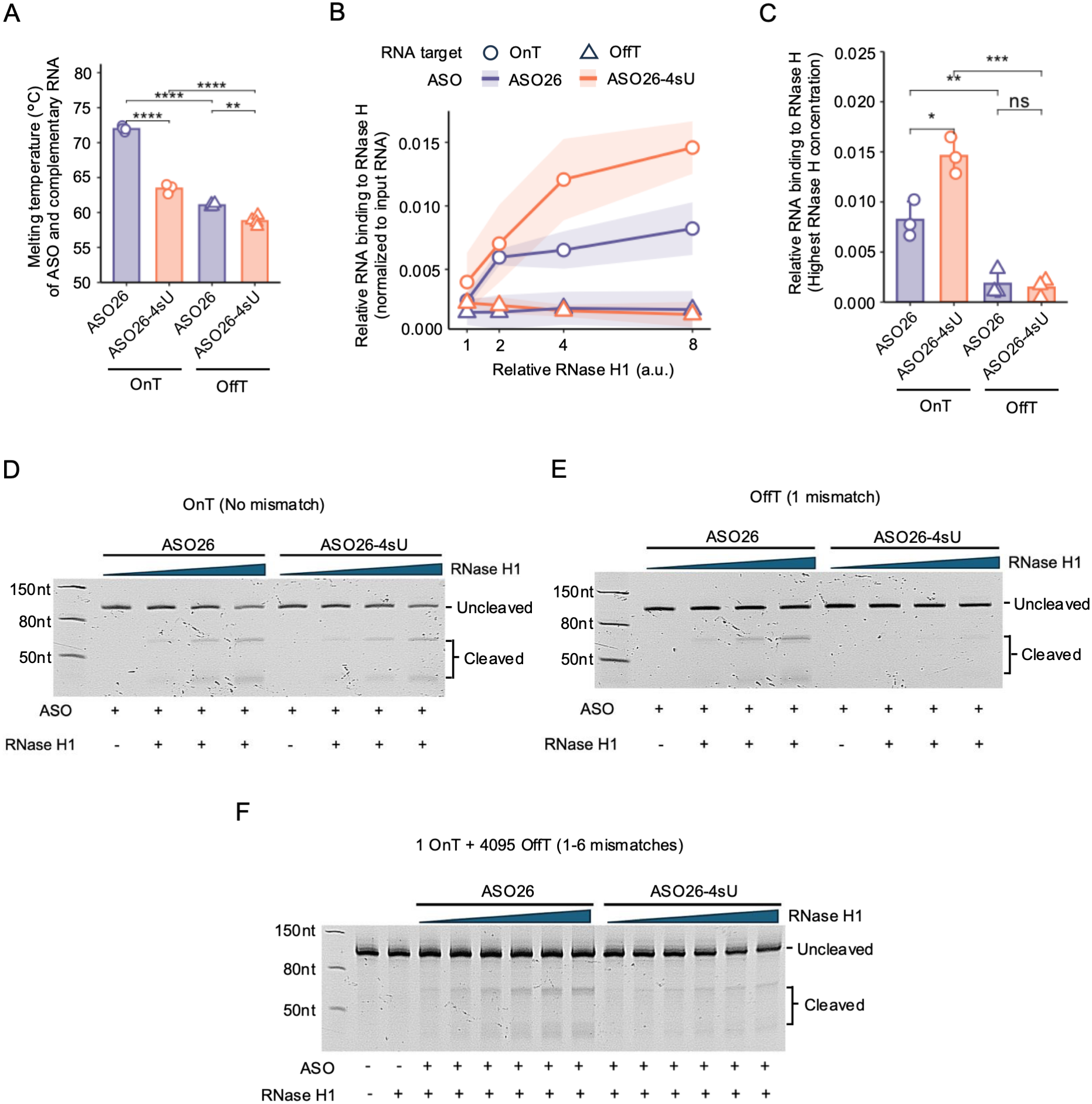
Enzymatic activity of RNase H1 dictates 4sU-ASO cleavage selectivity. **(A)** Melting temperature (Tm) analysis of ASO26 and ASO26-4sU heteroduplexes formed with OnT or OffT RNA sequences, as determined by High-Resolution Melting (HRM). **(B, C)** RNase H1 binding dynamics to the heteroduplexes described in (A). **(B)** Binding kinetics of RNA at various RNase H concentrations; solid lines represent the mean and shaded areas indicate SEM (n = 3 biological replicates). **(C)** Endpoint quantification of relative RNA recruitment at the highest enzyme concentration. Bars represent mean ± SEM (n = 3 biological replicates). *\*P < 0.05, **P < 0.01*; ns, not significant by two-tailed Student’s t-test. **(D-F)** *In vitro* cleavage kinetics using immunoprecipitated human RNase H1. Cleavage profiles were resolved on a 15% denaturing urea gel across an enzyme titration in the presence of ASO26 or ASO26-4sU for **(D)** a perfectly complementary OnT RNA, **(E)** a single-mismatch OffT RNA, and **(F)** a degenerate RNA library containing 4,096 unique sequences spanning 0 to 6 mismatches.

Since heteroduplex stabilization did not explain the effect of 4sU modification on cleavage specificity, we tested if the modification alters RNase H binding to ASO-RNA heteroduplex. We performed a binding assay using V5-tagged human RNase H1 to measure the apparent affinity of the enzyme to various heteroduplexes (Fig. 4B, C; Supplementary Table S3). As expected, RNase H bound ASO-OnT heteroduplex with much higher apparent affinity compared to ASO-OffT sequence (Fig. 4C). Interestingly, 4sU modification significantly increased ASO affinity to OnT heteroduplex but not OffT heteroduplex (Fig. 4C). While RNase H binding results may explain the selectivity of 4sU ASO, they do not reconcile with a reduction in OffT cleavage shown by the modified ASO in cell-based transcriptomics (Fig. 3E).

We therefore checked if RNase H activity was altered when its substrate contained 4sU modified ASO. We used a gel-based assay to quantify ASO-mediated cleavage of 120-nt-long RNA with a 14-nt-long ASO-target sequence. Human RNase H1 cleaved the RNA with fully complementary OnT sequence in concentration- and ASO-dependent manner (Fig. 4D). Cleavage of the OnT RNA was similar for ASO with and without 4sU (Fig. 4D). We then tested an OffT RNA containing a sequence with a single mismatch with ASO sequence. Remarkably, 4sU-modified ASO cleaved the OffT sequence significantly less than the parental ASO (Fig. 4E). We then used a pool of 4096 sequence-variants having any of the 4 nucleobases at 6 positions within the RNA sequence (4^6^=4096; see methods and Supplementary Table S3). Only one of these RNA variants was fully complementary to the ASO sequence, and the rest of 4095 sequences had one to six mismatches with ASO. Similar to the effects on the transcriptome seen in cell-based assays (Fig. 3E), there was a significant reduction in cleavage of the pooled RNA sequence variants when 4sU-modified ASO was used relative to the parental ASO (Fig. 4F). Given that cleavage of the OnT RNA was similar for ASO with and without 4sU (Fig. 4D), the reduced cleavage of pooled RNA with 4sU-modified ASO further confirms that RNase H activity is substantially reduced when its substrate contained 4sU modified ASO and OffT RNA. Taken together, the molecular mechanism underlying 4sU-modified ASO selectivity in cellular transcriptome appears to be the modulation of RNase H enzymatic activity against OffT RNA.

## Discussion

Our study makes three key claims based on experimental observations. First, cytotoxicity caused by several ASOs in cultured cell lines can be eliminated by knocking down RNase H1, implicating RNase H1 in the mechanism underlying acute ASO cytotoxicity. Second, 4sU substitution in place of T in the ASO sequence significantly reduces ASO cytotoxicity. Third, 4sU-substituted ASOs retain OnT cleavage efficiency while reducing OffT cleavage compared to the parental ASOs, thus improving substrate specificity. Taken together these observations suggest a potential mechanism of ASO cytotoxicity: ASO could cause RNase H1-dependent OffT cleavage and downregulation of near-cognate RNA targets. If these OffT transcripts are essential for cell viability, then ASO could cause cytotoxicity. The quantitative extent of cytotoxicity would depend on the extent of downregulation of OffT transcripts and their contribution towards cell viability. However, we have not provided evidence that OffT downregulation directly results in caspase activation and cytotoxicity. To prove such a mechanism would require over-expression of OffT transcripts to compensate for the ASO-mediated downregulation of their endogenous counterparts. Given the breadth of OffT downregulation in cells exposed to some ASO (e.g. in Fig. 3C), an experimental over-expression of thousands of OffT is impractical. Nonetheless, the data presented in this study are consistent with OffT-downregulation as a likely mechanism of ASO cytotoxicity reported in literature (9, 13, 24).

Independent of the mechanisms underlying ASO cytotoxicity, the enhancement of substrate specificity (Fig. 3) and reduction in ASO toxicity (Fig. 2) due to 4sU substitution are critical findings for future therapeutic development. The reduced perturbation of cellular transcriptome upon 4sU-modified ASO exposure aligns with *in vitro* reduction in OffT effects of the modified ASO. 4sU modification plays an important role in natural RNAs. In bacterial and archaeal tRNAs, 4sU at position 8 is indispensable for promoting essential tertiary interactions, where its absence leads to a marked decrease in the overall Tm of the molecule (25). Other biophysical studies suggest 4sU may slightly increase the thermodynamic stability of canonical U-A base pairs (26).

If challenges in scalability of 4sU-incorporated ASO synthesis, the general reactivity and physiological stability of 4sU-modified ASO, this nucleobase modification could be incorporated into future ASO design. *In vivo* experiments and broader testing across variety of ASO types will be required to ascertain the commercial viability of the 4sU-modified ASO. If 4sU indeed reduces cytotoxicity by enhancing target specificity, the modification can be used in any nucleic-acid-based therapeutic that depends on hybridization with endogenous DNA or RNA. siRNA and guide RNA used in CRISPR/ Cas9 therapeutics are potential candidate therapeutics for future research.

How nucleobase modifications reduce OffT downregulation and cytotoxicity is an active area of ongoing research. Distinct nucleobase modifications had wide range of alterations in cytotoxicity and OnT downregulation (Fig. 2B and C). rT, rU, **Ψ** and m1**Ψ** are chemically not very different (Fig. 2A), and none of these ASO modifications was effective in OnT downregulation (Fig. 2C). Yet, only rU substantially reduced cytotoxicity (Fig. 2B). Similarly, 2sU, 4sU, 4sdT and 4sdU are chemically similar to each other (Fig. 2A), and all these ASO modifications were compatible with OnT downregulation (Fig. 2C). Yet, only 4sU and 4sdT significantly reduced cytotoxicity (Fig. 2B). 4th position on the Uracil ring seems to be an important place for modifications for future exploration. An exhaustive modification profiling of each of the four endogenous bases would be the obvious next step for academic/ industry stakeholders in the ASO therapeutic space.

How 4sU modification reduces RNA-ASO heteroduplex stability and yet increases apparent binding affinity of RNase H1 remains unknown. Structural studies will be required to understand if RNase H1 prefers to bind to less stable heteroduplexes, or if the conformational distortions caused by 4sU:A base-pairing increases RNase H1 binding to heteroduplex. Computational simulations using alpha-fold-predicted protein: RNA structures are not sufficiently refined to test RNA modifications. A key finding of this study is that the precise placement of 4sU within the DNA gap significantly influences its cytotoxicity profile. For example, 4sU incorporation at the 3rd versus the 5th position in the gap of ASO26 yielded differential reductions in cytotoxicity (Fig. S4). This positional sensitivity mirrors observations made with sugar modifications. Previous reports have demonstrated that the thermodynamic stabilization provided by LNA modifications is highly position-dependent; LNA incorporation in the centre of an oligonucleotide typically yields the greatest increase in Tm whereas modifications toward the termini have a more attenuated effect (27). Systematic data will be required to understand how position of the nucleobase modification alters heteroduplex stability, RNase H1 affinity and ASO cytotoxicity. Such data will inform rational ASO design to maximize the “specificity window”—the gap between OnT and OffT cleavage by including 4sU modification at appropriate locations within the ASO sequence.

## RESOURCE AVAILABILITY

**Lead Contact: Ritwick Sawarkar**, MRC Toxicology Unit, University of Cambridge, Cambridge, United Kingdom.

## Material availability

This study did not generate new unique reagents that are not commercially available.

## Data and code availability

All data supporting the findings of the current study are available within the article and its Supplemental Information files or from the corresponding authors upon reasonable request. The sequencing data are accessible through GSE346867, with the reviewer token gvwfqiauxtahbsf.

## ACKNOWLEDGEMENTS

The authors thank Anders Dahlén and Felix Xu for discussions on nucleobase synthesis and ASO incorporation, Sebastian Prill for valuable suggestions and advice on cell viability assays, and to Roberto Campalastri for validating the off-target prediction pipeline. D.V.L. and R.G. were supported by the AstraZeneca Postdoc Program. This work was supported by funds from Medical Research Council (MRC) grants - programme grant to R.S., TransNAT grant to A.E.W. and R.S., and Prosperity partnership grant to A.E.W., M.M.F. and R.S., and individual fellowship for Y.W. (Cambridge Trust Studentship).

## AUTHOR CONTRIBUTIONS

R.S. and D.V.L. conceived the project and designed the experiments. D.V.L., Y.W., R.G. conducted the experiments. M.N. synthesized ASOs. L.K., D.V.L., Y.W. carried out computational analyses. S.L., M.M.F, A.E.W., P.A. and R.S. provided advice. Y.W. and R.S. wrote the manuscript with input from all authors. P.A. and R.S. supervised the study.

## Supplementary Table legends

**Supplementary Table S1**. **Non-nucleobase-modified ASOs.** Overview of unmodified ASOs evaluated in this study, detailing names in the current study, original names adapted from previous literature, toxicity assessment methods, chemical modification patterns, 5′ to 3′ sequences, molecular weights, intended target transcripts, and predicted off-target sites across the human transcriptome.

**Supplementary Table S2. Nucleobase-modified ASOs.** Summary of nucleobase-modified ASOs analyzed in this study, detailing names in the current study, modification types and positions, intended target transcripts, 5′ to 3′ sequences, and molecular weights.

**Supplementary Table S3. Other oligos.** List of additional oligonucleotides used in this study, including sequences and applications for HRM assays, RNase H1 binding, and RNase H1 cleavage assays.

---

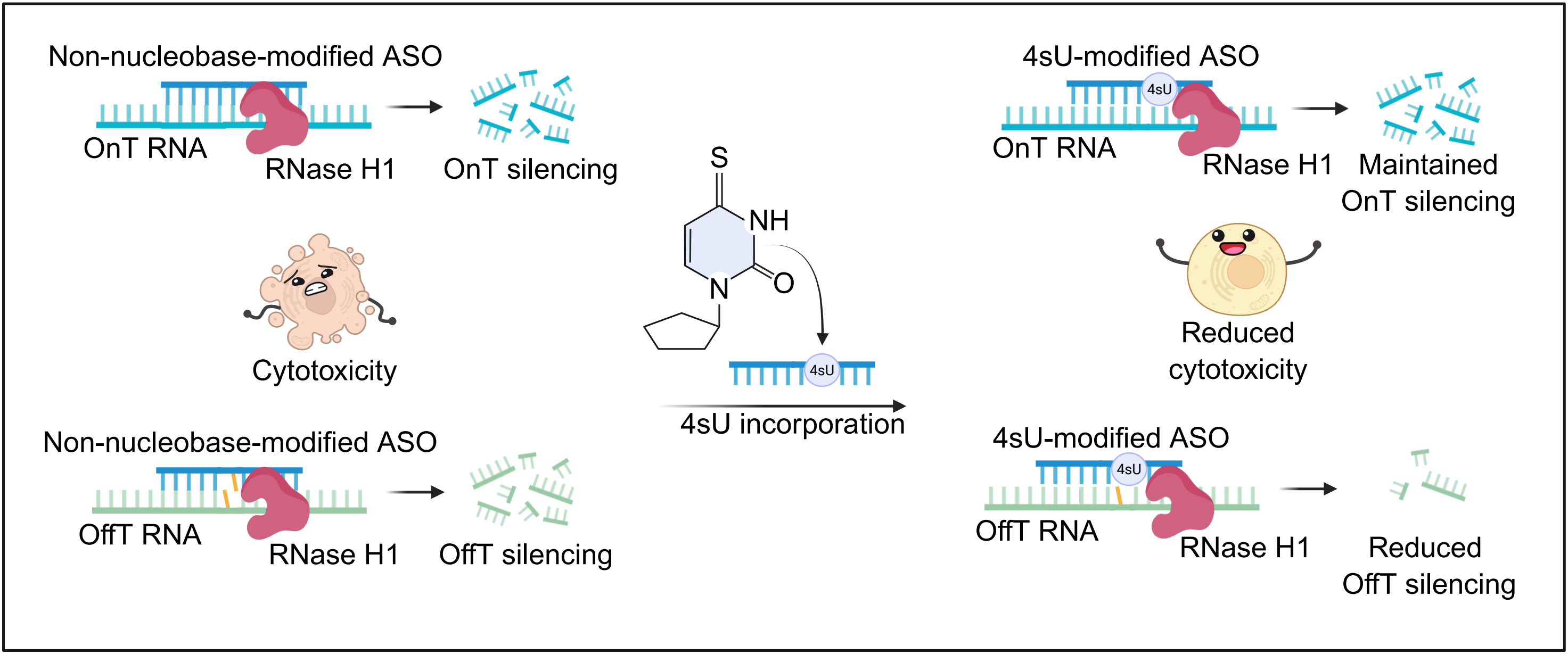

