## Supplementary figures for "4-Thiouridine substitution mitigates RNase H1 off-targeting and toxicity of gapmer antisense oligonucleotides"

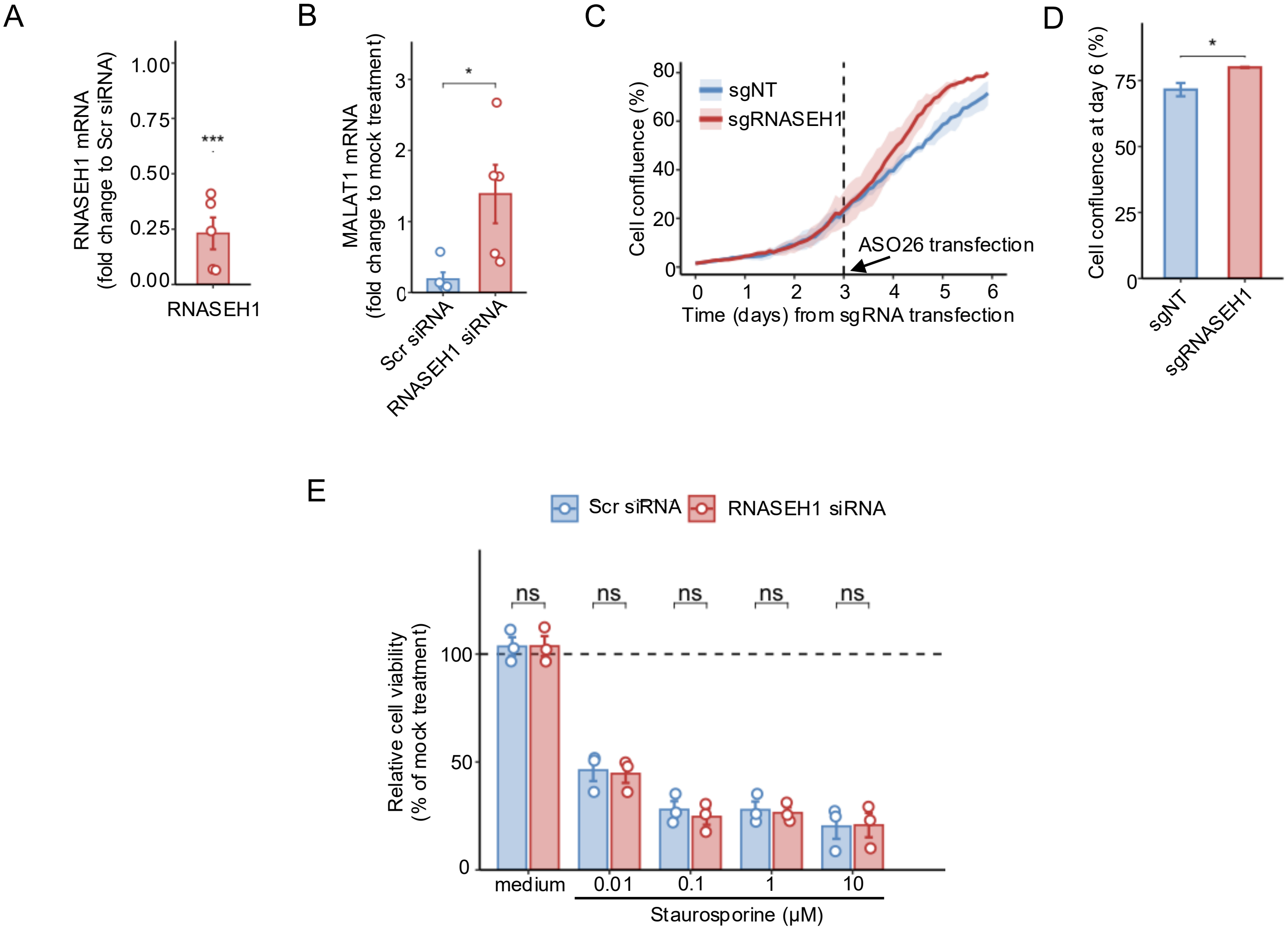


**Figure S1 (related to Figure 1). Validation of RNase H1 knockdown and its impact on additional ASOs and staurosporine-induced toxicity.**

**(A, B)** Validation of siRNA-mediated RNASEH1 knockdown and functional impairment. **(A)** qPCR analysis of endogenous RNASEH1 mRNA levels in PC9 cells transfected with scrambled control (Scr siRNA) or RNase H1-targeting siRNA (RNASEH1 siRNA). **(B)** Functional validation of knockdown. PC9 cells were treated twice with the indicated siRNAs for 24 h followed by transfection with a MALAT1-targeting ASO; target knockdown was assessed by qPCR 48 h post-transfection. Data represent mean ± SEM (n = 5 biological replicates). $*P < 0.05$, $***P < 0.001$ by two-tailed Student's t-test.

**(C, D)** Real-time and endpoint monitoring of PC9 cell proliferation under gymnotic uptake of additional ASOs. Cells were transfected with non-targeting control (sgNT) or RNase H1-targeting sgRNA (sgRNaseH1) and treated with 20 µM of ASO26. Real-time phase object confluence monitoring is shown in **(C)**, where the vertical dashed grey line denotes the time of ASO addition on day 3; solid lines represent the mean and shaded areas indicate SEM (n = 3 biological replicates). Corresponding endpoint quantifications at ~6 days post-seeding are shown in **(D)**; bars represent mean ± SEM (n = 3 biological replicates). $*P < 0.05$ by Welch's t-test.

**(E)** Impact of RNase H1 depletion on staurosporine-induced toxicity. Cell viability at 72 h post-treatment was evaluated in PC9 cells following staurosporine administration under Scr siRNA or RNASEH1 siRNA conditions. Data represent mean ± SEM (n = 3 biological replicates). ns, not significant by Šídák's multiple comparisons test.

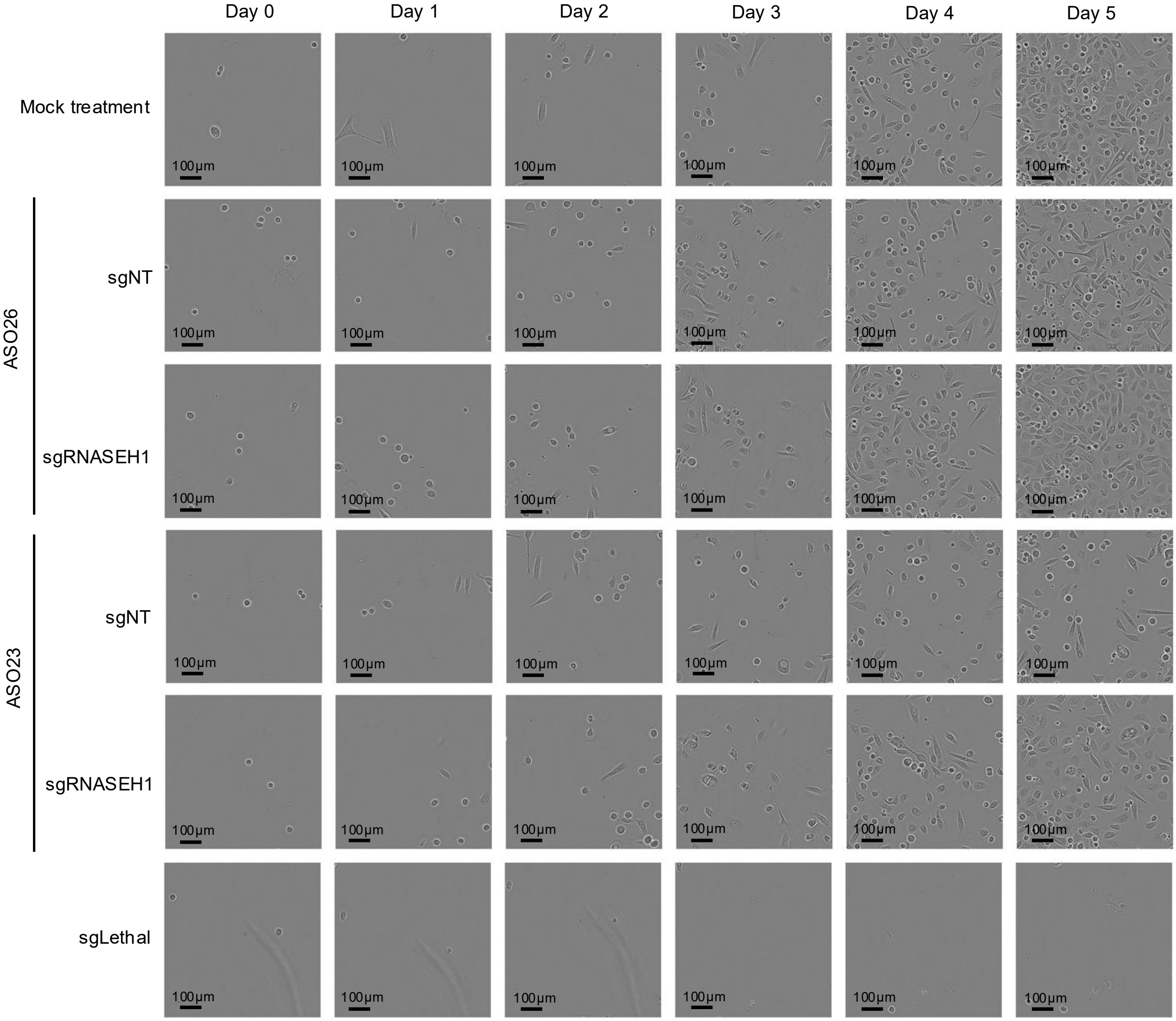


**Figure S2 (related to Figure 1). Time-resolved rescue of ASO-induced toxicity by RNase H1 depletion.** Representative phase-contrast microscopy snapshots capturing PC9 cell proliferation from Day 0 to Day 5 under gymnotic uptake of ASO23 or ASO26 (20 µM). Transfection and gymnotic treatment conditions match those described in Fig. 1D and Fig. S1C.

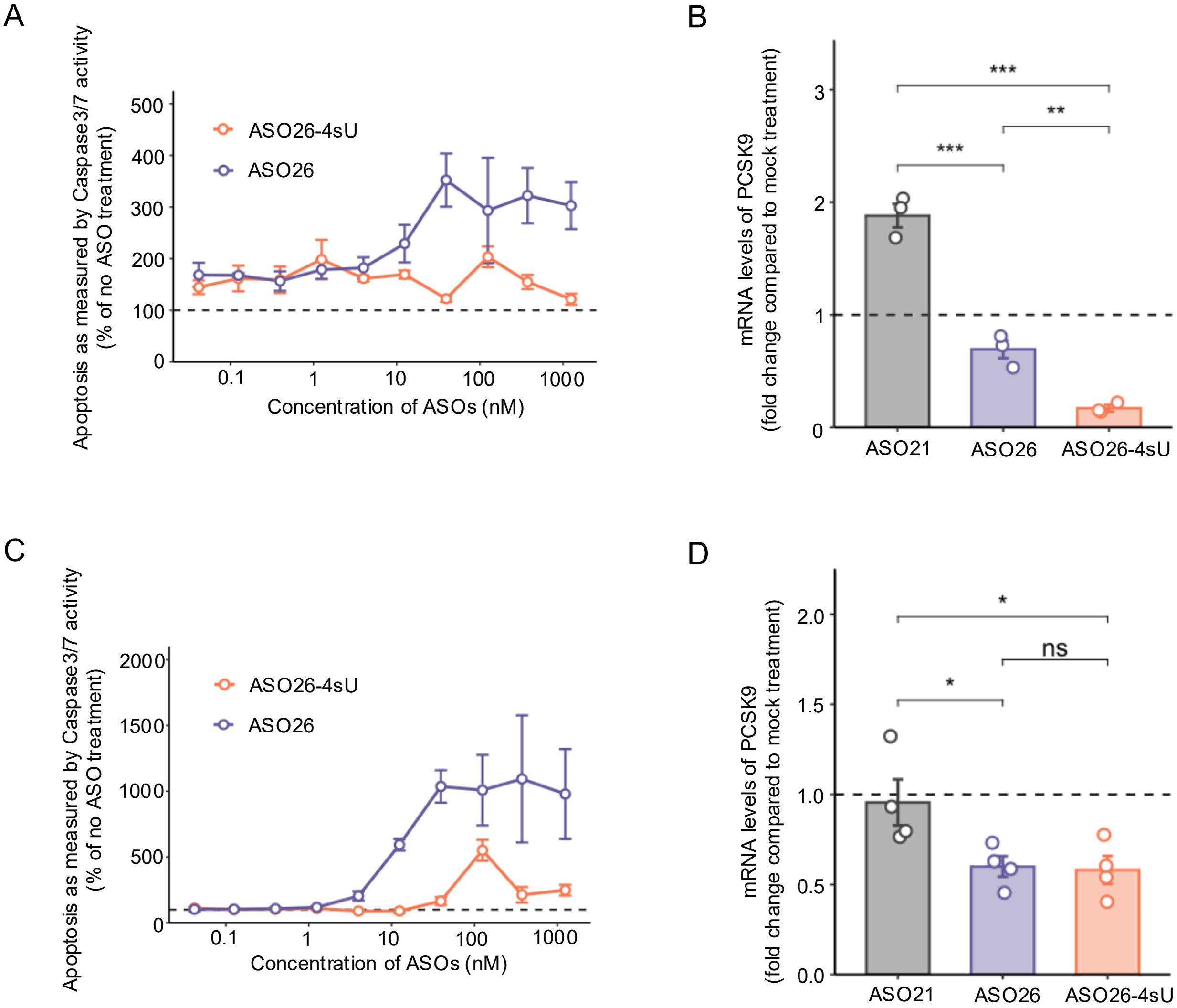


**Figure S3 (related to Figure 2). 4sU modification reduces toxicity while maintaining OnT silencing in additional cell lines.**

**(A-D)** Cross-cell line evaluation of apoptosis and on-target silencing of ASO26-4sU. Apoptosis induction **(A, C)** and corresponding PCSK9 mRNA silencing potency **(B, D)** were quantified in **(A, B)** A549 cells, and **(C, D)** HepG2 cells relative to the ASO26. Data are represented as mean ± SEM (n = 3) independent experiments. $*P < 0.05$; $**P < 0.01$ *and* $***P < 0.001$*,* ns, not significant by two-tailed Student’s t-test.

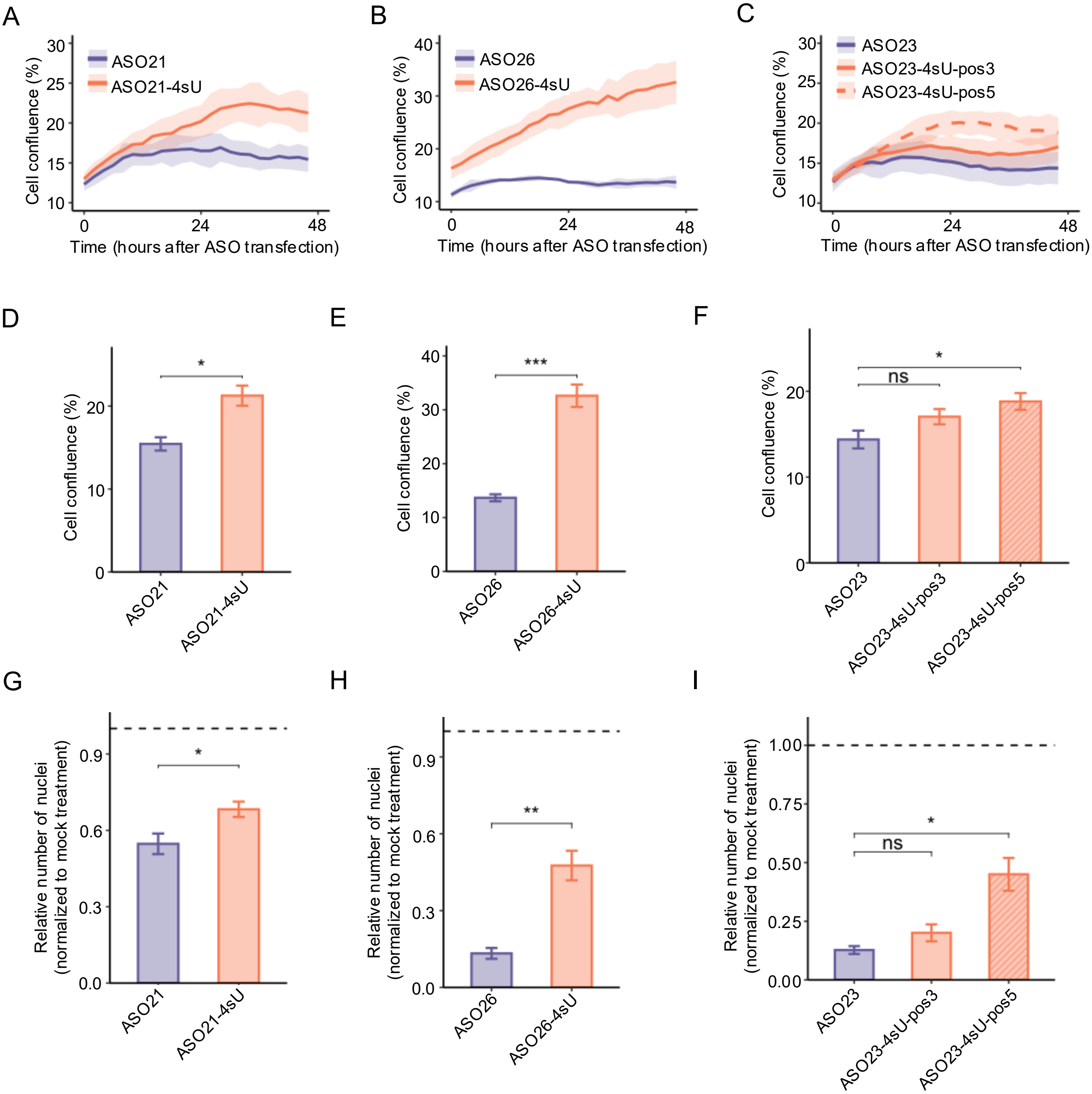


**Figure S4 (related to Figure 2). 4sU modified ASOs demonstrates markedly lower toxicity compared to their parental ASOs.**

**(A–F)** Real-time and endpoint monitoring of PC9 cell proliferation following transfection (125 nM) with parental or 4sU-modified ASOs. Proliferation curves are shown for **(A)** ASO21 vs. ASO21-4sU, **(B)** ASO26 vs. ASO26-4sU, and **(C)** ASO23 vs. ASO23-4sU-pos3 or ASO23-4sU-pos5 (modified at position 3 or 5). Solid lines represent the mean and shaded areas indicate SEM (n = 3 biological replicates). Corresponding endpoint quantifications at ~48 hours post-seeding are shown in **(D)**, **(E)**, and **(F)** respectively; bars represent mean ± SEM (n = 3 biological replicates).

**(G–I)** Immunofluorescence-based quantification of cell density. Relative nuclei counts (normalized to Mock control) were determined 48 h post-transfection (125 nM) for **(G)** ASO21 and ASO21-4sU, **(H)** ASO26 and ASO26-4sU, and **(I)** ASO23 and its 4sU derivatives. Bars represent mean ± SEM (n = 3 biological replicates). $*P < 0.05$, $**P < 0.01$; ns, not significant by Welch's t-test.

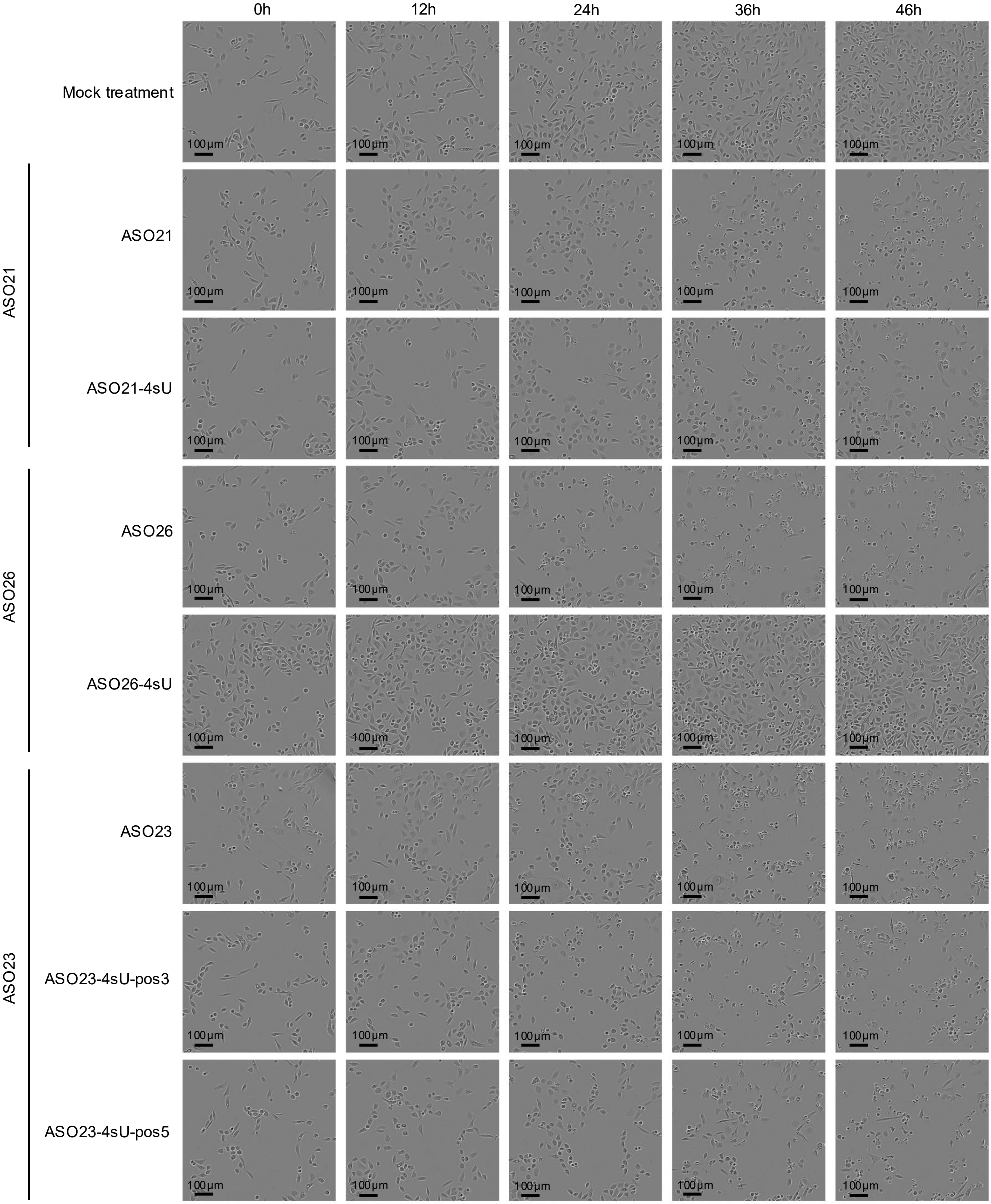


**Figure S5 (related to Figure 2). Time-resolved rescue of ASO-induced toxicity by 4sU substitution.** Representative phase-contrast microscopy snapshots capturing PC9 cell proliferation from 0 to 46 h following transfection (125 nM) with parental ASOs (ASO21, ASO23, ASO26) or their respective 4sU-modified counterparts.

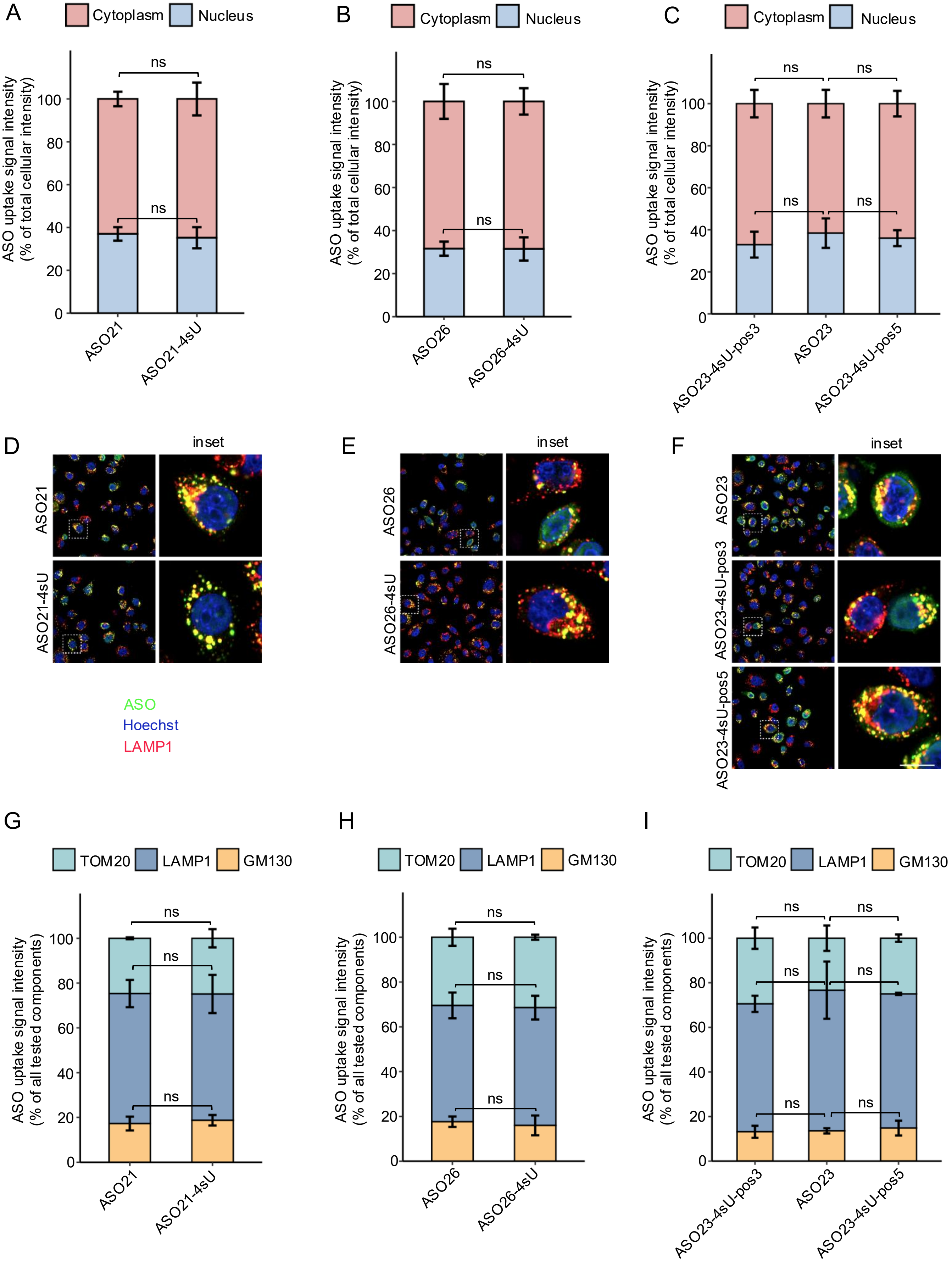



**Figure S6 (related to figure 2). 4sU modifications preserve the subcellular localization of ASOs.**

**(A–C)** Subcellular distribution of parental versus 4sU-modified ASOs. Quantitative immunofluorescence analysis of nuclear and cytoplasmic ASO intensities 48 h post-transfection (125 nM) for **(A)** ASO21 vs. ASO21-4sU, **(B)** ASO26 vs. ASO26-4sU, and **(C)** ASO23 vs. ASO23-4sU-pos3 or ASO23-4sU-pos5. Bars represent mean ± SEM (n = 3 biological replicates); ns, not significant by Welch's t-test.

**(D–F)** Representative immunofluorescence micrographs displaying intracellular ASO trafficking and compartmentalization. Panels illustrate the spatial distribution of the indicated ASO variants (green) relative to nuclei (Hoechst; blue) and lysosomes (LAMP1; red).

**(G–I)** Organellar colocalization analysis of 4sU-modified ASOs. Immunofluorescence-based quantification of parental and 4sU-modified ASO localization within specific organellar compartments—including mitochondria (TOM20), lysosomes (LAMP1), and the Golgi apparatus (GM130)—following transfection at 125 nM. Bars represent mean ± SEM (n = 3 biological replicates). ns, not significant by Welch's t-test.

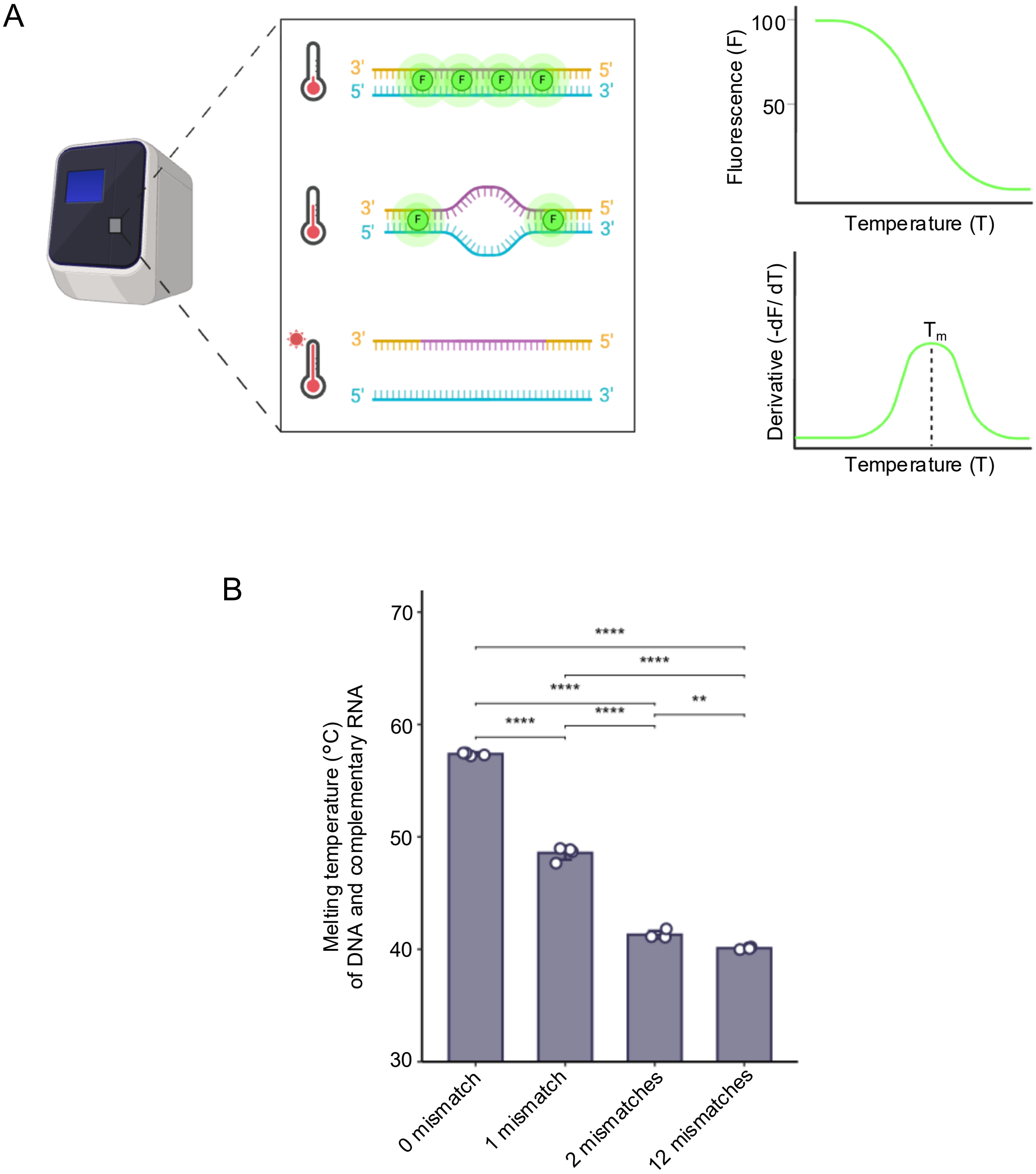


**Figure S7 (related to Figure 4). Scalable HRM profiling enables precise discrimination of single-mismatch RNA–DNA hybridization.**

**(A)** Schematic overview of the High-Resolution Melting (HRM) principle, illustrating the deployment of EvaGreen intercalating dye to monitor heteroduplex dissociation as a function of temperature.

**(B)** Tm analysis of RNA–DNA duplexes harboring zero, one, two, or 12 mismatches, demonstrating the sensitivity of HRM in resolving duplex stability at single-nucleotide resolution. **$P < 0.01$, ****$P < 0.0001$ by two-tailed Student’s t-test.
